# A quencher-complementary DNA strand enhances the adenosine response of an Ade1301b-based aptamer beacon across different buffer and salt conditions

**DOI:** 10.64898/2026.12.08.772447

**Authors:** Yuko Nakamura, Tatsuo Nakamura

## Abstract

Bimolecular aptamer beacons are simple fluorescent sensors, but improving their response often requires probe redesign or additional optimization. Using an Ade1301b-based adenosine beacon as a model system, we evaluated how the length and concentration of short DNA strands complementary to the quencher strand, termed response-enhancing strands (RESs), affect fluorescence response enhancement. We also examined the enhancement under different buffer and salt conditions. We estimated the apparent dissociation constant and model-derived detection and quantification limits. Three candidate RESs of different lengths (12, 10, and 8 nucleotides) were tested at three concentrations. The 8-mer showed no appreciable effect, whereas the 10-mer and 12-mer enhanced the adenosine-dependent fluorescence response, generally with greater enhancement at higher concentrations. The fully complementary 12-mer produced the greatest response at 80 nM, the highest concentration tested. Enhancement was observed in Tris, HEPES, and phosphate buffers. In Tris–HCl buffer, the 12-mer increased the response across all tested salt conditions and attenuated the reduction observed in NaCl-containing buffers. Under the conditions used for quantitative analysis, 80 nM of the 12-mer decreased the apparent dissociation constant from 29.9 to 5.24 µM. Model-derived detection and quantification limits decreased from 3.64 to 0.177 µM and from 14.6 to 0.576 µM, respectively.

## Introduction

Aptamers are short single-stranded nucleic acids selected in vitro by systematic evolution of ligands by exponential enrichment (SELEX)^[1]^ and are widely used as molecular recognition elements in analytical and diagnostic applications.^[2–4]^ Adenosine is a signaling nucleoside with roles in physiological regulation and disease,^[5]^ and circulating adenosine has been investigated as a cardiovascular biomarker.^[6]^ DNA aptamers for adenosine and adenosine triphosphate (ATP) have been studied for decades, beginning with the classical adenosine-binding DNA aptamer,^[7]^ and Li and Liu summarized aptamer-based strategies for recognizing adenosine, ATP, and related compounds.^[8]^ Ade1301b, a more recently selected DNA aptamer, binds adenosine with a *K*_d_ of 0.23 μM, approximately 30-fold higher affinity than the classical aptamer, as determined by isothermal titration calorimetry.^[9]^ Aptamer beacons convert target-induced changes in nucleic acid conformation or interstrand interactions into fluorescence signals.^[10,11]^ In bimolecular beacons, an aptamer strand is hybridized with a complementary strand, with a fluorophore attached to one strand and a quencher to the other. Hybridization brings the fluorophore and quencher into close proximity, allowing fluorescence quenching.

Target binding can alter interstrand interactions and the distance between the labels, producing a change in fluorescence intensity.^[12]^ Because the two strands can be designed and synthesized separately,^[13]^ duplex stability can be adjusted. Stronger hybridization can reduce background fluorescence but may also suppress the target-dependent response, creating a trade-off between background and response. The Ade1301b-based beacon constructed with a 6-carboxyfluorescein (FAM)-labeled aptamer strand and a quencher-labeled strand showed an apparent *K*_d_ of 19 μM, which is approximately 80-fold higher than the *K*_d_ of the aptamer determined by isothermal titration calorimetry.^[9]^ This difference was attributed to competition from the quencher-labeled strand.^[9]^ Auxiliary nucleic acid strands have been used to modulate the response of aptamer-based beacons. For example, a complementary DNA enhanced the signal response of a molecular beacon probe for aflatoxin B1,^[14]^ and Puyat et al. showed that a competing strand that hybridizes with the released complementary strand reduces the apparent *K*_d_ of an adenosine aptamer–complement duplex.^[15]^

In this study, we used an Ade1301b-based adenosine beacon^[9]^ as a model system to evaluate the dependence of fluorescence response enhancement on the length and concentration of short unlabeled oligonucleotides complementary to the quencher strand. We refer to these oligonucleotides as response-enhancing strands (RESs).

We also evaluated the enhancement by the selected RES under different buffer and salt conditions. Finally, we estimated the apparent dissociation constant and model-derived limits of detection and quantification from fitted adenosine concentration–response curves.

## Materials and Methods

### Reagents and beacon preparation

All chemical reagents were of analytical grade and purchased from FUJIFILM Wako Pure Chemical Corporation (Japan). The FAM-labeled aptamer strand, Black Hole Quencher 1 (BHQ1)-labeled quencher strand, and Oligo DNA-3 were synthesized by Eurofins Genomics (Japan), and Oligo DNA-1 and Oligo DNA-2 were synthesized by Integrated DNA Technologies (USA). Oligonucleotide sequences and labeling positions are listed in Supplementary Table S1.

The Ade1301b-based beacon was prepared according to the design of Ding and Liu,^[9]^ using the same aptamer and quencher strand sequences. The aptamer and quencher strands were mixed at concentrations of 1 and 2 µM, respectively, giving a 1:2 molar ratio. The aptamer strand was labeled with FAM, and the quencher strand was labeled with BHQ1 instead of Iowa Black FQ. The annealing buffer was modified to 10 mM Tris–HCl (pH 8.0), 50 mM NaCl, and 1 mM ethylenediaminetetraacetic acid (EDTA). The mixture was heated to 95°C for 2 min, cooled to 25°C over 30 min, and stored at −20°C. The same annealing conditions were used for all experiments.

Beacon concentrations were defined as aptamer strand concentrations. The beacon stock concentration was therefore 1 µM.

### Fluorescence measurements

Fluorescence was measured in 96-well plates using a Synergy H1 microplate reader (BioTek, USA) at 30°C, with excitation and emission wavelengths of 480 and 530 nm, respectively, and a reaction volume of 100 µL. For assays in 100 mM Tris–HCl (pH 8.0), the beacon stock was diluted to 0.1 µM in the same buffer. For assays in 50 mM potassium phosphate (pH 8.0) or 50 mM HEPES (pH 8.3), the beacon stock was diluted to 0.1 µM in ultrapure water instead of Tris–HCl to minimize Tris carryover. Reactions were initiated by adding 20 µL of this solution to 80 µL of the assay mixture, giving a final beacon concentration of 20 nM. MgCl_2_ and NaCl were added at final concentrations of 0.1 mM and 100 mM, respectively, where indicated. Final adenosine and RES concentrations, final buffer compositions, and measurement times are specified in the figure legends. Plates were shaken for 10 s before fluorescence acquisition, and all measurements were performed in technical triplicate.

Data analysis

Fluorescence changes were calculated as *F* – *F*_0_. For time-course measurements, *F*_0_ was the mean initial fluorescence at 0 min of each condition (Fig. 1B–E) or the mean initial fluorescence at 0 min of the 0 µM adenosine control (Fig. 2C), recorded immediately after the 10 s plate shaking. For adenosine concentration–response curves, *F*_0_ was the mean fluorescence at 0 µM adenosine at the corresponding measurement time. Mean concentration–response data from three technical replicates were fitted by nonlinear least-squares regression using the Solver add-in in Microsoft Excel^[16]^ (Fig. 1F, 2D):

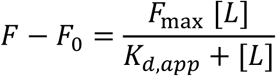

**Fig. 1.**
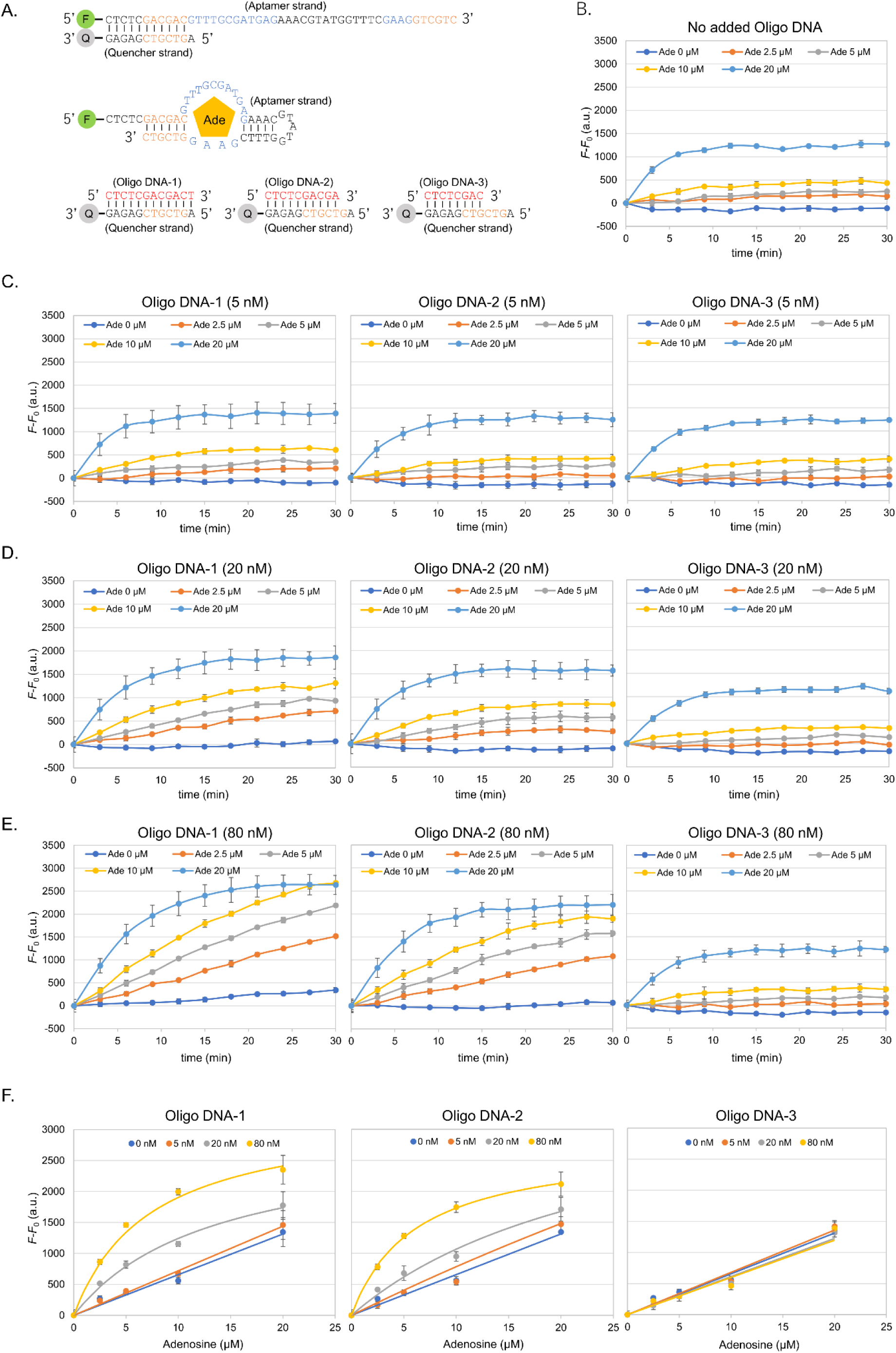
Structure of the bimolecular aptamer beacon and effects of candidate oligonucleotides on adenosine-dependent fluorescence responses. (A) Schematic sequences and strand interactions of the FAM-labeled aptamer strand, BHQ1-labeled quencher strand, and three candidate response-enhancing strands. Oligo DNA-1, Oligo DNA-2, and Oligo DNA-3 contain 12, 10, and 8 nucleotides, respectively, complementary to the quencher strand over the indicated regions. The schematic also depicts the proposed adenosine-bound state of the aptamer strand. (B–E) Time courses of fluorescence change in the presence of 0, 2.5, 5, 10, or 20 µM adenosine and the indicated concentrations of each candidate oligonucleotide: (B) No added Oligo DNA, (C) 5 nM, (D) 20 nM, and (E) 80 nM. Reaction mixtures contained 100 mM Tris–HCl (pH 8.0) and 20 nM aptamer beacon. (F) Adenosine concentration–response curves calculated from fluorescence changes at 21 min in panels B–E. Solid lines represent fitted curves. Data are presented as mean ± SD from three technical replicates. Ade, adenosine; F, FAM; Q, BHQ1; a.u., arbitrary units.

**Fig. 2.**
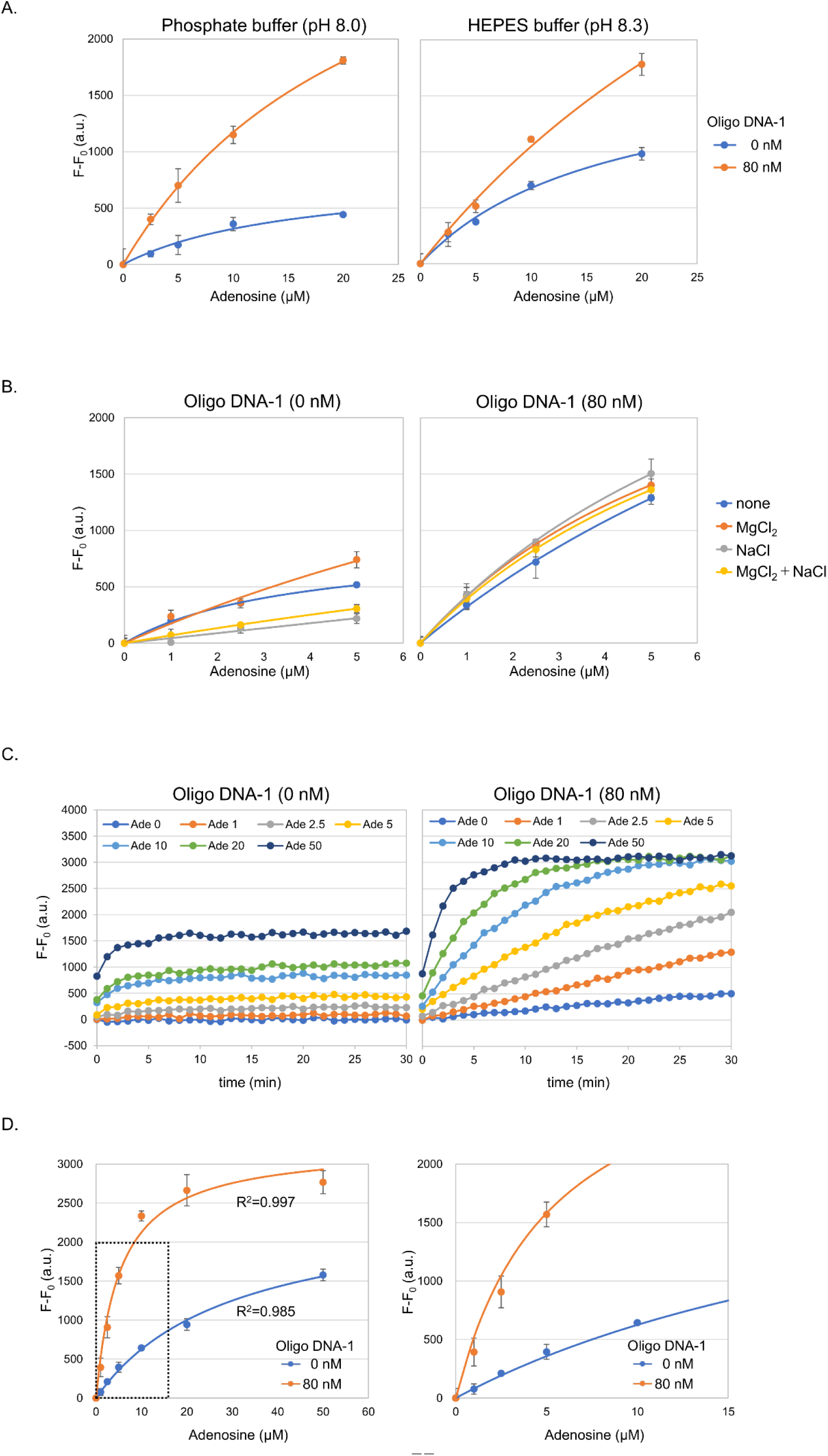
Effects of Oligo DNA-1 on adenosine-dependent fluorescence responses under different buffer and salt conditions. (A) Adenosine concentration–response curves in 50 mM potassium phosphate buffer (pH 8.0) and 50 mM HEPES buffer (pH 8.3). Adenosine concentrations were 0, 2.5, 5, 10, and 20 µM. (B) Adenosine concentration–response curves in 100 mM Tris–HCl (pH 8.0) with no added salt, 0.1 mM MgCl_2_, 100 mM NaCl, or both salts. Adenosine concentrations were 0, 1, 2.5, and 5 µM. Fluorescence changes in panels A and B were determined 15 min after reaction initiation. (C) Time courses of fluorescence change in the presence of 0, 1, 2.5, 5, 10, 20, or 50 µM adenosine. (D) Adenosine concentration–response curves generated from fluorescence changes measured at 15 min and fitted by nonlinear least-squares regression to a one-site binding model. The left panel shows the full concentration range, and the right panel shows an enlarged view of the region indicated by the dashed rectangle. Solid lines represent fitted curves; coefficients of determination (R²) are shown in the left panel. Reaction mixtures in panels C and D contained 100 mM Tris–HCl (pH 8.0), 0.1 mM MgCl_2_, and 100 mM NaCl. All reaction mixtures contained 20 nM aptamer beacon and either 0 or 80 nM Oligo DNA-1. Data are presented as means in panel C and as mean ± SD in panels A, B, and D, from three technical replicates. a.u., arbitrary units.

where [*L*] is the adenosine concentration, *F*_max_ is the fitted maximum fluorescence change, and *K*_d,app_ is an apparent response parameter.

Model-derived limit of detection (LOD) and limit of quantification (LOQ) estimates were calculated by substituting threshold values of 3.3 SD and 10 SD of the blank-subtracted response (*F* – *F*_0_, whose mean at 0 µM adenosine is zero; n = 3 technical replicates), based on the signal-threshold multiples in ICH Q2(R2),^[17]^ for (*F* – *F*_0_) in the inverse fitted equation:

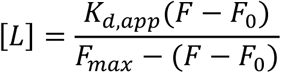

## Results and discussion

### Effects of RES length and concentration

In the Ade1301b beacon, adenosine binding is associated with dissociation of the quencher strand from the aptamer strand and an increase in fluorescence (Supplementary Fig. S1A).^[9]^ Puyat et al. used a competing strand to modulate the response of an aptamer–complement duplex.^[15]^ In this study, we applied this approach to the Ade1301b beacon by adding candidate RESs. These strands are expected to hybridize with the quencher strand released from the aptamer strand and may thereby reduce its re-association with the aptamer strand (Supplementary Fig. S1B). We designed three candidate RESs of different lengths: Oligo DNA-1 (12-mer), Oligo DNA-2 (10-mer), and Oligo DNA-3 (8-mer) (Fig. 1A, Supplementary Table S1). Each candidate was tested at 0, 5, 20, and 80 nM in reaction mixtures containing 20 nM beacon.

Oligo DNA-3 did not change the fluorescence response at any concentration tested (Fig. 1B–E). In contrast, Oligo DNA-1 and Oligo DNA-2 increased the adenosine-dependent fluorescence response, with greater enhancement generally observed at higher RES concentrations (Fig. 1C–E). Concentration–response curves showed the same trend (Fig. 1F). Among the conditions tested, 80 nM Oligo DNA-1 produced the greatest response, and it was used in subsequent experiments.

The 8-mer may be too short to hybridize stably under the assay conditions, as the stability of a short duplex depends on its length and sequence.^[18]^ The greater response with Oligo DNA-1 may be related to its full complementarity to the quencher strand. Oligo DNA-1 forms 12 base pairs with the quencher strand, whereas the aptamer strand forms 11 base pairs and has a single-nucleotide mismatch at the 5′ end of the quencher strand (Fig. 1A, Supplementary Table S1). This mismatch is present in the previously reported sequence pair^[9]^ and was retained in this study.

The difference in complementarity may make hybridization of a fully complementary RES with the quencher strand comparatively favorable and thereby contribute to the RES effect in this beacon. If so, differences in complementarity to the quencher strand between the aptamer strand and the RES may be relevant to the design of RES-assisted beacons. However, the contribution of the mismatch remains to be tested by directly comparing beacons with and without it.

### Responses under different buffer and salt conditions

The enhancement observed in Tris–HCl (Fig. 1) was also found in 50 mM potassium phosphate (pH 8.0) and 50 mM HEPES (pH 8.3), where the adenosine-dependent response was greater with 80 nM Oligo DNA-1 than without it (Fig. 2A). In the absence of Oligo DNA-1, the response in 100 mM Tris–HCl (pH 8.0) was lower in the presence of 100 mM NaCl or 0.1 mM MgCl₂ plus 100 mM NaCl than without added salt, whereas 0.1 mM MgCl₂ alone did not reduce the response. Adding Oligo DNA-1 increased the response under all tested salt conditions and attenuated the reduction observed in the NaCl-containing buffers (Fig. 2B).

Ions can affect nucleic acid duplex stability,^[19]^ and aptamer performance can vary with buffer and ionic conditions.^[20]^ Stabilization of the aptamer–quencher duplex by cations could make the quencher strand less readily released upon adenosine binding. However, the fluorescence response alone cannot distinguish this effect from changes in aptamer folding or target binding.

The RES effect was therefore not restricted to the Tris buffer used in the Fig. 1 experiments. It offers a way to improve the response under the tested conditions without redesigning the labeled strands.

### Quantitative evaluation

To evaluate the improvement in sensitivity quantitatively, we used 100 mM Tris–HCl (pH 8.0) containing 0.1 mM MgCl_2_ and 100 mM NaCl and extended the adenosine concentration range to 0–50 μM (Fig. 2C). Adenosine concentration–response curves were generated from fluorescence changes measured 15 min after reaction initiation and fitted to a one-site binding model. The measured data were well described by the fitted curves in both the absence and presence of 80 nM Oligo DNA-1 (R² = 0.985 and 0.997, respectively; Fig. 2D, left panel). An enlarged view of the low-to-intermediate concentration range showed greater fluorescence responses at lower adenosine concentrations in the presence of Oligo DNA-1 (Fig. 2D, right panel).

Oligo DNA-1 increased *F*_max_ from 2,490 to 3,240 a.u. and lowered the apparent *K*_d_ from 29.9 to 5.24 μM (Table 1). Consistent with these changes, the model-derived LOD and LOQ decreased from 3.64 to 0.177 μM (approximately 21-fold) and from 14.6 to 0.576 μM (approximately 25-fold), respectively (Table 1). Thus, adding Oligo DNA-1 improved the sensitivity of the Ade1301b beacon by more than an order of magnitude in the model-derived estimates.

**Table 1.** Model-derived analytical and apparent response parameters for adenosine detection.

|  | Oligo DNA-1<br>0 nM | Oligo DNA-1<br>80 nM | Ratio<br>(0 nM/80 nM) |
|---|---|---|---|
| LOD (µM) | 3.64 | 0.177 | 20.6 |
| LOQ (µM) | 14.6 | 0.576 | 25.3 |
| *K*<sub>d,app</sub> (µM) | 29.9 | 5.24 | 5.71 |
| *F*<sub>max</sub> (a.u.) | 2,490 | 3,240 | 0.769 |

Values were derived from a one-site binding model fitted to mean adenosine concentration–response data from three technical replicates at 15 min. LOD and LOQ were estimated by substituting threshold values of 3.3 SD and 10 SD of the blank-subtracted response at 0 µM adenosine, respectively, into the inverse fitted equation.

The apparent *K*_d_ reflects the response of the complete beacon system, including the aptamer strand, quencher strand, and RES. Ding and Liu reported an LOD of 1.1 μM for the Ade1301b beacon.^[9]^ Differences in assay conditions and LOD calculation methods preclude a direct comparison with our model-derived estimates. The lower apparent *K*_d_ with Oligo DNA-1 is consistent with the report by Puyat et al., in which a competing strand reduced the apparent *K*_d_ of an adenosine aptamer–complement duplex.^[15]^ Further studies on other aptamer–target systems and biophysical characterization of strand interactions will help establish the generality and mechanism of this RES approach.

Together, these results show that adding a RES improved the adenosine response of the Ade1301b beacon. The improvement depended on RES length and concentration and was observed across the buffer and salt conditions examined.

## Abbreviations

ATP: Adenosine triphosphate
BHQ1: Black Hole Quencher 1
EDTA: Ethylenediaminetetraacetic acid
FAM: 6-carboxyfluorescein
HEPES: 4-(2-hydroxyethyl)-1-piperazineethanesulfonic acid
LOD: Limit of detection
LOQ: Limit of quantification
RES: Response-enhancing strand
SD: Standard deviation
SELEX: Systematic evolution of ligands by exponential enrichment
Tris: Tris(hydroxymethyl)aminomethane

## Declaration of generative AI use

The authors used Perplexity (Perplexity AI; web version, accessed August–December 2026) to assist with translation and revision of a draft written by the authors. The authors reviewed and edited all AI-assisted content and take full responsibility for the final manuscript.

## Data availability statement

The fluorescence data and fitted parameters that support the findings of this study are available from the corresponding author, Tatsuo Nakamura, upon reasonable request.

## Supplementary information

Supplementary Table S1. Sequences of oligonucleotides used in experiments.

Supplementary Fig. S1. Schematic representation of the Ade1301b-based bimolecular aptamer beacon and the proposed role of the response-enhancing strand (RES).

