## Supplementary Fig. S1 for "A quencher-complementary DNA strand enhances the adenosine response of an Ade1301b-based aptamer beacon across different buffer and salt conditions"

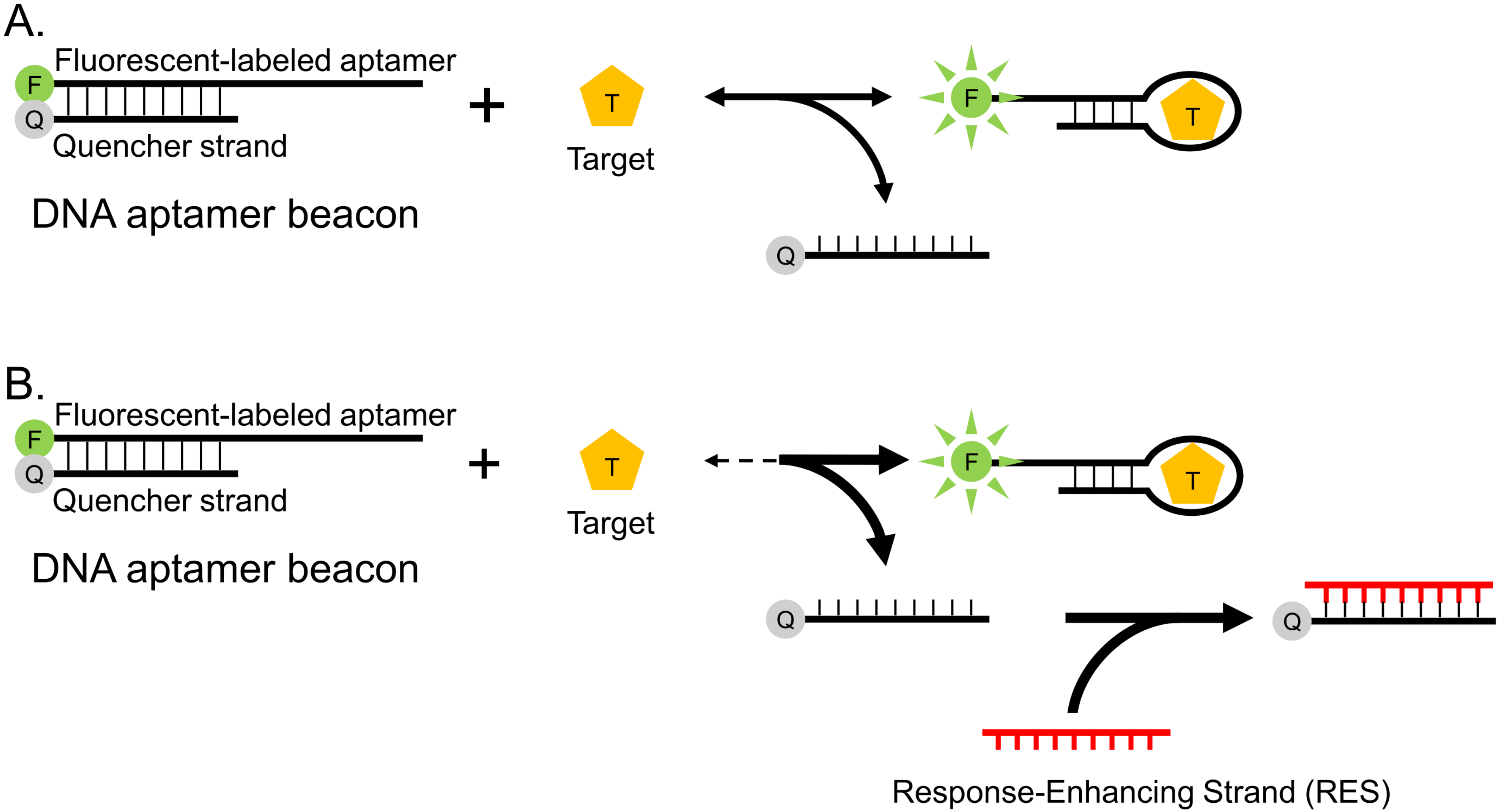


Fig. S1 Schematic representation of the Ade1301b-based bimolecular aptamer beacon and the proposed role of the response-enhancing strand (RES).

(A) In the present beacon design, the FAM-labeled aptamer strand is hybridized with the BHQ1-labeled quencher strand, resulting in low fluorescence. Adenosine binding is associated with a change in the equilibrium between the aptamer strand and the quencher strand, leading to an increase in fluorescence.

(B) Proposed role of the RES. The RES is designed to hybridize with the quencher strand after its dissociation from the aptamer strand and may thereby reduce re-hybridization of the quencher strand with the aptamer strand. T, target; F, fluorophore; Q, quencher.
