## Supplementary Table S1 for "A quencher-complementary DNA strand enhances the adenosine response of an Ade1301b-based aptamer beacon across different buffer and salt conditions"

Supplementary Table S1 Sequences of oligonucleotides used in experiments.

| DNA name | Sequence (from 5’ to 3’) |
| --- | --- |
| FAM-labeled aptamer strand | [FAM]CTCTCGACGACGTTTGCGATGAGAAACGTATGGTTTCGAAGGTCGTC |
| BHQ1-labeled quencher strand | AGTCGTCGAGAG[BHQ1] |
| Oligo DNA-1 | CTCTCGACGACT |
| Oligo DNA-2 | CTCTCGACGA |
| Oligo DNA-3 | CTCTCGAC |

FAM, 6-carboxyfluorescein; BHQ1, Black Hole Quencher 1. FAM and BHQ1 were attached to the 5’ end of the aptamer strand and the 3’ end of the quencher strand, respectively.
